# From field reports to climate grids: verifying collection localities of ticks (Acari: Ixodida) in Algeria, Morocco and Tunisia

**DOI:** 10.64898/2026.12.30.776738

**Authors:** Raouf Amara Korba, Belkacem Aimene Boulaouad, Saïd Chaouki Boubidi, Tahar Kernif

## Abstract

Georeferencing errors in vector occurrence datasets can silently distort climate-based distribution and disease-risk models. In these models, each tick record takes the climate of the grid cell where it is placed. We traced 754 Algerian, Moroccan and Tunisian records in a regional compilation to 125 country-specific reference entries. Of these, 71 entries representing 65 publications documented 135 collection localities. These comprised 91 stations, 19 geographical areas and 25 administrative areas. Fifteen localities had no corresponding row in the compilation, including 11 Tunisian delegations from one study. A further 51 place names lacked a stated extent. Positions were consistent with the source description at some geographical scale for 87 localities, including six checked only for membership of the named delegation. The comparison identified 24 displacements, three transcription errors and four justified corrections by the compilers. A separate count by publication and locality identified 23 losses of precision. Climate and elevation were compared at seven stations, six in Morocco and one in Algeria, most selected because of suspected discrepancies. At four Moroccan stations, displacements of 162–397 km changed assigned annual precipitation by 95–588 mm on the WorldClim grid. These examples show that a displaced record can carry the climate of another place into a model. They cannot establish how often this occurs. For each locality, the register gives the source and evidence for its position, allowing modellers to audit spatial uncertainty before predicting distributions or disease risk.

## Introduction

Ticks are haematophagous ectoparasites that transmit a wide range of pathogens, including viruses, bacteria and protozoa, to humans and to domestic and wild animals (Jongejan and Uilenberg 2004; de la Fuente et al. 2008). Knowing where they occur helps to direct surveillance and control. Baldwin et al. (2022), for example, related nymphal tick densities at 24 sampled sites to the surrounding habitat and mapped exposure risk at a resolution of 200 m to target public health interventions. Tick records are also linked to climate grids to describe the conditions in which ticks were collected (Estrada-Peña 2023) and to build species distribution models (Pérez-Otáñez et al. 2024; Zhou et al. 2025). The Maghreb is a case in point. *Hyalomma marginatum* Koch, 1844, the principal vector of Crimean-Congo haemorrhagic fever virus, occurs in Algeria, Morocco and Tunisia, and models of its distribution based on compiled records cover North Africa (Celina et al. 2023; Hekimoglu et al. 2023).

All these uses depend on a point on a map standing for the place where the ticks were collected. If the point is in the wrong place, the record takes the climate of that place, and the error can pass into any map or model that uses it. Bloom et al. (2018) showed that checking and correcting the positions of herbarium specimens changed the predictions of distribution models built from them. A field report may give a coordinate, a place name or a description of the area surveyed, and a compiler converts this information into a common format. A town name, for example, can refer to a collection in the town itself or to a survey of the surrounding district. The coordinate should therefore match the scale at which the source locates the collection.

Algeria, Morocco and Tunisia offer a demanding test of how precisely tick records are located. Over a few hundred kilometres, the region passes from Mediterranean forests on the coastal ranges, through the high plateaux and steppes, to the Sahara, and the Atlas ranges add steep elevational gradients. Le Houérou (1995) places the arid steppes of North Africa between the 400 and 100 mm isohyets of annual precipitation, and the hyper-arid Saharan zone below 100 mm. The northern ranges can receive more than 600 mm. Where the relief is steep, a position error of a few tens of kilometres can move a record into another bioclimatic zone. For these reasons, records from the Maghreb are both valuable for regional analyses and particularly exposed to georeferencing errors.

The point-radius method of Wieczorek et al. (2004) describes a locality with a point and a radius large enough to include all plausible positions. Georeferencing guidelines recommend keeping the locality description and the basis of the coordinate and of its uncertainty (Chapman and Wieczorek 2020). In specimen records shared through the Global Biodiversity Information Facility (GBIF), Marcer et al. (2022) found that relatively few records reported both coordinates and a measure of uncertainty. Tick compilations handle spatial precision in several ways. A synopsis of the ticks of Algeria grades each record from exact coordinates to unknown locality (Mechouk et al. 2022). The German tick atlas assigns records to classes of spatial precision (Rubel et al. 2021). In a compilation for *Ixodes trianguliceps* Birula, 1895, Rubel and Kahl (2023) distinguished coordinates of different origins and checked the plausibility of records before analysing climate. Noll et al. (2023) excluded records whose locations were less precise than their review of Western Palearctic ticks required.

Matulis et al. (2025) assembled published tick records from seven countries in North and West Africa. Their data file, hereafter the compilation, keeps the original coordinates of each record next to a harmonised coordinate, the compilation point, and its uncertainty radius. When a source gave only a place name, the compilers used a gazetteer and could fall back on an administrative unit when the locality was unclear. Lilak et al. (2024) used a similar procedure for six countries in sub-Saharan Africa. Automated checks such as those of Zizka et al. (2019) can flag records placed at the centroid of a country or province. Only the field report or its supplement, however, can show what the source actually reported. The bibliographic reference attached to each row makes it possible to check whether the source could locate a collection more precisely. It also helps distinguish discrepancies introduced during compilation from those already present in the field report.

Even when the circle defined by this radius contains the collection locality, the climate can vary within it. Cheng et al. (2021) used simulations to show that assigning occurrences to the centroids of spatial units can change the environmental values used in models. Using georeferenced plant specimens, Park and Davis (2017) found that the climate at county centroids represented the rest of the county less well in counties with greater variation in elevation. Naimi et al. (2014) linked the effect of positional uncertainty on model performance to how quickly environmental conditions change over short distances. These studies call for comparing the climate at the reported collection site with the values at the compilation point and across its circle. Annual precipitation is a convenient variable to illustrate such comparisons in the Maghreb. It is a broad proxy for the moisture conditions that limit the off-host survival of ticks (Needham and Teel 1991), and it follows the main gradient of the region, from the Mediterranean coast to the Sahara.

This study traces tick records from Algeria, Morocco and Tunisia to the field reports and supplements cited in a regional compilation. The main aim was to establish where ticks had been collected, distinguish individual stations from areas and assess how closely the compilation represented those localities. Selected cases illustrate how differences in position affect the climate and elevation assigned to a record. The resulting register links each collection locality to its source and to the evidence for its position, so that users can decide which records suit a given map or model.

## Materials and methods

### What counted as a collection locality

All records from Algeria, Morocco and Tunisia in the compilation (Additional file 2 of Matulis et al. 2025) were examined. For each country, the compilation rows were grouped by bibliographic reference, and each group formed a reference entry. A paper covering two countries therefore gave two reference entries but counted once among the publications. The country and the Sequence number together identify a row. The locality as written, original coordinate, compilation point and uncertainty radius were retained. In each accessible field report, the passage, site table or supplement that described the collections was read. When only an abstract or an extract was available, this limitation was recorded. Two authors checked images of the source tables and the main findings. These checks focused on selected evidence. No measure of agreement between readers was calculated.

A first count showed that the rule for counting a locality left room for interpretation, in particular for place names without a stated extent. The rule was then written out as follows, and all reference entries were reviewed again with it. This clarification came after the first results were known. It did not use the distance to the compilation point, the climate or the number of localities obtained.

A place counted as a collection locality when the source attributed at least one tick to it. Places where the source reported no tick did not count, even when the compilation listed a record there. The locality was a station when the source described a single site, such as a farm, a cave or a pasture, or a named or coded site with its own coordinate. It was a geographical area when the collections came from a place with identifiable limits, such as an island, a national park or a forest. It was an administrative area when the source showed that it had studied a municipality or a similar unit. When the source reported ticks for a place name without showing whether this meant a site, a town or a municipality, the name was set aside and listed separately. Provinces and regions without stated limits, and tick counts pooled over several places, were not counted. Each locality counted once, whatever its number of rows, publications or campaigns. Totals are given with and without administrative areas.

### Positions and findings

The position of each locality came from the coordinate printed in the source or its supplement, from an independent publication on the same collection, or from a gazetteer when the source gave only a name. For six Tunisian delegations known by name only, the compilation point, which falls inside the named delegation, was kept. Stations known only to lie in or near a named town were left without a position, except for two whose municipality served as the reference for a displacement. Where a position was available, it was compared with the description in the source and with OpenStreetMap, queried through Nominatim in November and December 2026 (OpenStreetMap contributors 2026). A position was rated as consistent when a feature with the name given in the source lay within 5 km, or when the position fell inside the named unit or matched the description. This check holds at the scale of the feature found, which may be the site itself, a village, a municipality or a province. It does not establish the exact point where the ticks were collected. A position was rated as not confirmed when the name was missing from the gazetteer or lay farther away, and as in conflict when the printed coordinate contradicted the description, the country or another pair printed for the same place. When independent evidence showed where the site lay, the position was corrected and the printed pair was kept in the register. No position was retained for three localities whose printed pairs were contradictory or invalid. The compilation cites GeoNames in the georeferencing sources of 630 rows. For Béni Ounif, the town reference in GeoNames (2504594) and the boundary of Béchar Province (geoBoundaries, Algeria, ADM1, 2017) provided two checks on the national point. Neither locates the collection itself.

Every compilation row linked to a locality was examined, with the coordinate printed in its own source when there was one. Great-circle distances to the compilation point were compared with the radius, allowing for the rounding of printed coordinates. A finding was a documented difference between the compilation and the source, in one of three categories. A place described in the same way in several publications and given the same compilation point counted as one finding. A displacement required evidence that placed the collection elsewhere and ruled out the compilation point for all the ticks of the rows concerned; otherwise it was classed as probable and not counted. A justified correction was a change by the compilers supported by independent geographical evidence, and a transcription error was a coordinate miscopied or wrongly converted from the source. When the error was already in the source and the compilation repeated it, the case was listed separately as a source inconsistency. When the compilation used the right place but its circle missed the printed coordinate, or covered only part of the municipality studied, the radius was recorded as too small, without counting a displacement. Rows whose cited source reported no tick at the site, or did not contain the record, were listed separately.

A loss of precision was recorded when a single point used for a country or for several sites had an uncertainty circle that encompassed a more precisely described site. These losses were counted separately by publication and place. The national points were 28° N, 3° E for Algeria (normally 1,151 km radius), 28.5° N, 10° W for Morocco (1,116 km) and 34° N, 9° E for Tunisia (422.7 km). The two national circles used for the climate comparison extend across borders and over the sea. The analysis used the circles as supplied, without clipping them to national boundaries, and omitted positions without grid data for the variable concerned.

### Locality register and map

Table S1 (Online Resource 1) lists the 135 localities with their position, its basis, the result and scale of the check, the printed precision and its rounding margin, the relevant compilation rows, the distance from the compilation point and whether the position lies within the radius. A second sheet links the localities to 303 compilation rows, with the coordinate printed in each source and its own distance. The rounding margin is a conservative bound. Half a unit of the last printed digit was converted at 111.32 km per degree on each axis, giving at most 0.93 km per axis and about 1.3 km along the diagonal for a coordinate printed to the minute. This overestimates the east–west component at these latitudes. Table S1 also lists the place names set aside, the other places not counted and the field reports. Table S2 (Online Resource 2) gives the evidence for each finding and its location in the source. Distances were computed on a sphere with a radius of 6,371.0088 km. Fig. 1 was generated in R 4.6.2 with sf 1.1.3, terra 1.9-50 and ggplot2 4.0.4. Relief shading used the 30-arc-second WorldClim 2.1 elevation grid (Fick and Hijmans 2017). Country outlines came from the R package maps 3.4.4, with the boundary at 27°40′ N redrawn (Fig. 1). The country counts retain the original assignments in the compilation, including three rows coded as Morocco south of this line (453, 462 and 465).

**Fig. 1.**
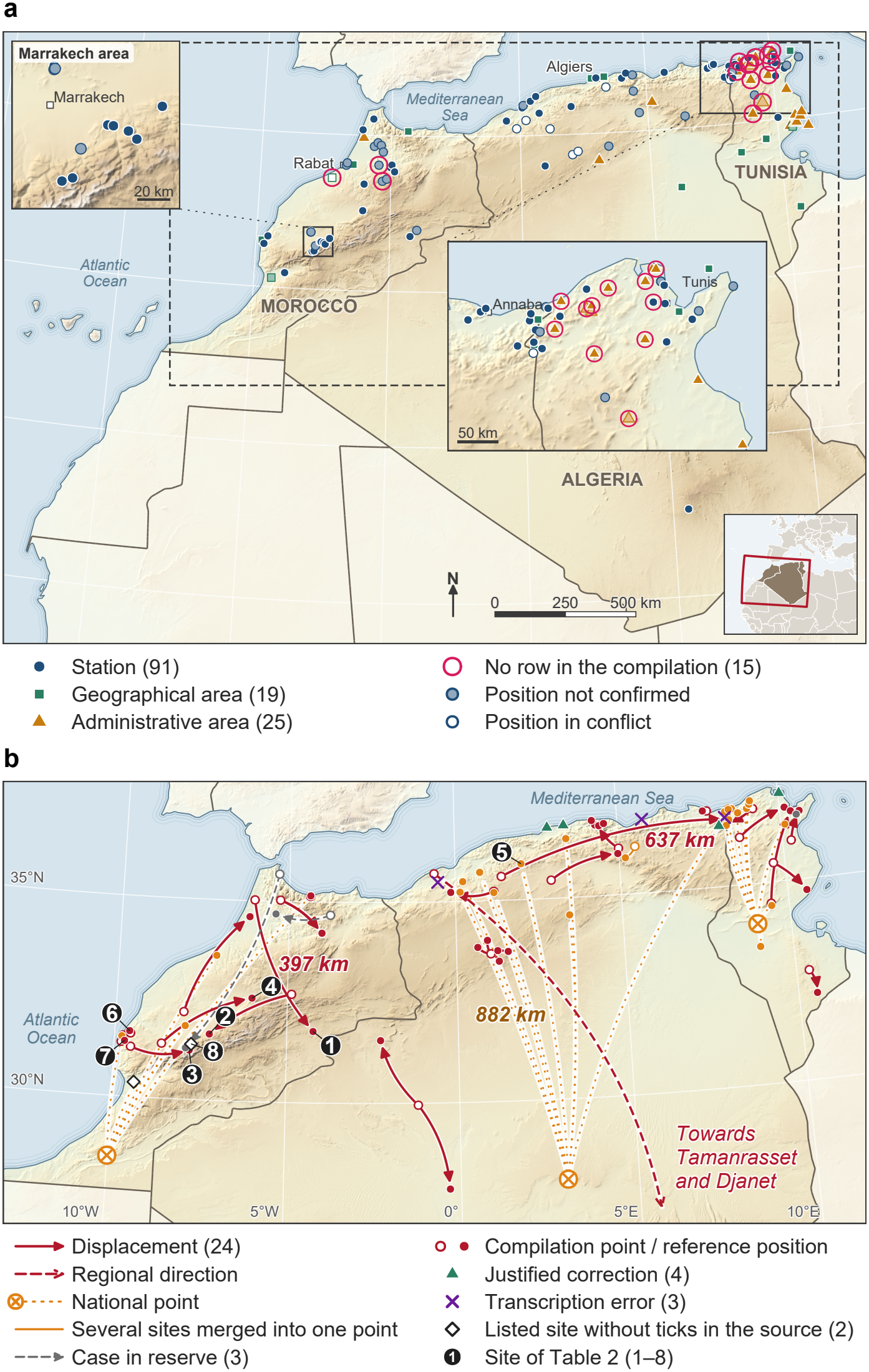
Tick collection localities in Algeria, Morocco and Tunisia and the findings of the review. a Localities of Table S1, with separate symbols for stations, geographical areas and administrative areas. Solid symbols mark positions consistent with the place named in the source, pale symbols positions that could not be confirmed and open symbols positions in conflict. Nine localities are not plotted. Six lacked a published position and three had contradictory or invalid coordinates. Circles mark the 15 localities without a row in the compilation. Insets enlarge the Marrakech area and north-eastern Algeria with northern Tunisia. In the locator map, only the three study countries are shaded. The dashed rectangle marks the extent of panel b. b Findings from Table S2. Solid red links join compilation points to published or reference positions for displacements. In Kabylia, one arrow summarises five localities of a single case, whose positions are shown individually. The open dashed red arrow shows the regional direction, towards Tamanrasset and Djanet, of the tracks described in the source. Dashed orange links show losses of precision due to a national point, and solid orange links show localities merged into one point. Grey links show cases kept in reserve. Green triangles mark justified corrections and purple crosses mark transcription errors. Diamonds mark two sites listed in the compilation where the source recorded no ticks. Circles with orange crosses show national points. Site numbers follow the row order of Table 2. One displacement without a reference position, three source inconsistencies and two losses of precision documented at regional scale (Table S2, C31, S01 to S03, L02 and L20) are not drawn. Relief from the WorldClim 2.1 elevation grid (Fick and Hijmans 2017)

### Comparing the climate assigned to a station

We fixed the list of eligible stations and the thresholds defined below before extracting any climatic values. The distances and the reasons for examining each station were already known at that point. A station was eligible when it had both a compilation point and a published coordinate that could be verified independently. Verification required a named geographical feature, in the correct administrative unit, within 5 km of the printed coordinate. At Had Draa and Sidi Kaouki the feature identified only the municipality, so for these two stations the comparison used the grid cell at the coordinate printed in the field report. Two published coordinates required interpretation. At Ait El Qaq the minute and second digits ran together, and at El Ksiba the hemisphere labels were inconsistent with the named town (Table S1, MA10 and MA25). The eligible stations over-represent problematic records because checks focused on suspected discrepancies. Before counting them, we had set a minimum of 30 eligible stations from six campaigns for any pooled summary. Only eight sites qualified, so the comparison is descriptive: each site is reported separately, and no inference is drawn about how often the assigned climate changes across the compilation.

The second review of the entries showed that one of the eight sites, Tnine de l’Ourika, was not a collection locality, because the source had found no ticks there (Široký et al. 2009). The compilation nevertheless lists a record at this site. Its comparison was therefore kept, since the list had been fixed in advance, but it is reported apart from the seven collection stations. Stations that entered the register after the list was fixed were not compared.

For each site, the maximum temperature of the warmest month, the minimum temperature of the coldest month, annual precipitation and precipitation seasonality were extracted from WorldClim 1.4 (nominal period 1960–1990) at 2.5 arc-minutes (Hijmans et al. 2005). The WorldClim 2.1 elevation grid supplied terrain heights at the same resolution (Fick and Hijmans 2017). Each comparison used the same grid at both positions to isolate the effect of location. Each point received the value of the cell that contains it. To represent the use of the radius, 4,096 sampled positions were drawn at random, uniformly by area, within the circle around the compilation point. For each variable, the median over the sampled positions with data is hereafter called the median within the circle. The value at the compilation point and the median within the circle were then compared with the value at the published coordinate. All layers used the same sampled positions for a given site. These comparisons were run in R 4.4.3 with terra 1.9-50 (random seed 20261123).

A difference was considered notable when either temperature differed by at least 1 °C, or annual precipitation by at least 10% of its value at the published coordinate. For elevation, a change of class was notable, with lower class boundaries at 200, 600 and 1,200 m. These thresholds are conventions for interpretation; no threshold specific to ticks was found in the literature consulted. A difference of 1 °C corresponds to about 150–180 m of elevation, for lapse rates between 0.56 °C per 100 m (Feeley and Silman 2010) and the standard-atmosphere value of 0.65 °C per 100 m. Precipitation seasonality was reported as a continuous difference. The elevation comparison was repeated with the class boundaries shifted by 100 m in either direction, and at a grid resolution of 5 arc-minutes. For missing grid values, a sensitivity analysis used the nearest valid cell sharing an edge, where available. A second threshold for the climatic variables was one quarter of the interquartile range across the eight published coordinates. This threshold was also calculated without the site where no ticks had been found. Where a field report gave the elevation of its site, the compilation point and the published coordinate were compared with it on the 30-arc-second WorldClim 2.1 elevation grid, with a tolerance of 100 m (Feeley and Silman 2010).

After seeing the values at the compilation points and the medians within the circles, we added an exploratory comparison for annual precipitation. Among the same sampled positions, it counted those whose annual precipitation differed by strictly less than 10% from the value at the published coordinate. The denominator was the number of sampled positions with precipitation data, counting repeated positions in the same cell. This proportion estimates how much of the part of each circle covered by the climate grid has precipitation similar to that at the published coordinate. A separate exploratory check examined rounding of the published coordinates at the seven collection stations. For each station, the comparison was repeated for every cell overlapping the rectangle defined by half a unit of the last reported digit on each axis (Table S1). Cells touching only its boundary were excluded.

Generative AI tools, including Claude (Anthropic) and ChatGPT (OpenAI), assisted with data extraction and checking, coding and writing. The authors made all scientific decisions and take full responsibility for the content.

## Results

### Collection localities

The three countries accounted for 754 compilation rows and 125 reference entries. Of these entries, 71 contributed at least one locality and 54 contributed none. For 27 of the latter, the source identified only a broad area or country, and for 14 the extent of a named place was unclear. Five had pooled counts or unresolved site codes, three gave only the place of examination or seizure, and three had unnamed sites or map symbols alone. For the remaining two entries (one row each), only an abstract or a bibliographic record was available. The data archive lists the sequences and outcome of each entry (reference_entries.csv).

In total, 65 publications documented 135 collection localities (Table 1, Fig. 1a and Table S1). These comprised 91 stations and 44 areas, of which 19 were geographical and 25 administrative. Without the administrative areas, 110 localities remain. A further 51 place names had documented ticks but no stated extent (35 in Algeria, 10 in Morocco and 6 in Tunisia). Table S1 lists 18 other exclusions. Seven surveyed places were not counted because the source reported no tick there. Eight had counts that could not be assigned to a particular place and three were regional mentions without defined limits.

**Table 1.**
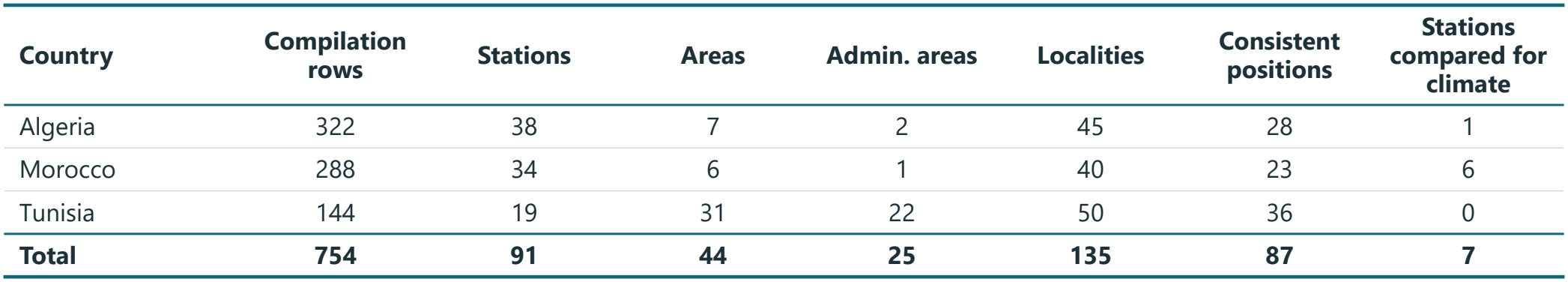
Collection localities documented by the source studies, by country. Countries follow the compilation. The area column includes the administrative areas (admin.), which are also given separately. Consistent positions include the four that were corrected. The stations compared for climate are counted in the station column; Tnine de l’Ourika, a surveyed site without ticks, is not included.

| **Country** | **Compilation rows** | **Stations** | **Areas** | **Admin. areas** | **Localities** | **Consistent positions** | **Stations compared for climate** |
|---|---|---|---|---|---|---|---|
| Algeria | 322 | 38 | 7 | 2 | 45 | 28 | 1 |
| Morocco | 288 | 34 | 6 | 1 | 40 | 23 | 6 |
| Tunisia | 144 | 19 | 31 | 22 | 50 | 36 | 0 |
| **Total** | **754** | **91** | **44** | **25** | **135** | **87** | **7** |

Fifteen of the 135 localities had no corresponding row in the compilation. Three were stations and one was a forest. Eleven are Tunisian delegations from the study of Benyedem et al. (2022). Of the 15 delegations in that study, one (El Hessiene) had a row attributed to that paper and three (Amdoun, El Alia and Kalaa Kebira) had rows from other publications. The other four were Raba Harcha and the Balcon d’Ito (Norte et al. 2022, supplement), a farm near Saïda (Bouattour et al. 1996) and the Nèfifik forest (Estrada-Peña et al. 2014).

### Checks of the positions

The positions of 87 localities were consistent with the place named in the source, including four that were corrected. The feature found was a named site or a settlement for 48 of them, a municipality, delegation or sector for 33, a park, forest or bounded region for four, and only a province or a distance to a town for two. For six of the 33 administrative matches, the compilation point was retained inside the named Tunisian delegation. A distance of zero in these six cases follows from reusing the point and provides no independent check of the collection coordinates. Another 32 positions could not be confirmed, ten were in conflict and six stations had no published position. Among the 91 stations, 50 positions were consistent, 27 were not confirmed, eight were in conflict and six were missing. Of the 50 consistent station positions, seven matched a named site, 31 a settlement and ten an administrative unit. The remaining two checks used a province or a distance to a town.

Some conflicts arose in the field reports themselves. The oak forest of El Jouza, in north-western Tunisia, was sampled in several campaigns, whose reports print three different pairs, 2.7 to 15.5 km apart. It was kept as one area, without a single position. In Harris et al. (2013), the coordinates printed for Zemmouri, Guertoufa, Saf Saf and Aïn Chorfa lie 21 to 42 km from places of the same name. Reading the digits after the decimal point as minutes (for example, 36.46 and 3.41 as 36°46′ N and 3°41′ E for Zemmouri) places the four points within 3 to 8 km of their namesakes. This pattern suggests a conversion error before publication. In Bendjeddou et al. (2016), the coordinates printed for a cave near El Kala and for a tunnel near Berrahal, 84 km apart, appear to have been interchanged. The two sites of Lakehal et al. (2020) have separate tick counts, but their printed coordinates do not match their descriptions relative to Aflou. The pair printed for Jendouba, in Tunisia, by Estrada-Peña et al. (2014) falls in Algeria.

### Differences between the compilation and the sources

The comparison gave 31 findings from 28 publications (Fig. 1b and Table S2). There were 24 displacements and three transcription errors. In four cases, geographical evidence supported a correction made by the compilers. In six of the 24 displacements, the source ruled out the compilation point without establishing a locality eligible for the register. The 31 findings therefore cannot be expressed as a proportion of the 135 localities. The displacements for which a position is known ranged from 1.5 km at the Cala Iris islet to 637 km at El Ghora. In 12 of the 24 displacements, the compilation point belonged to a homonym or to a place with a similar name. In 13, the compilation had kept the coordinate printed in the source in its original field but used another point; five cases fall in both groups. Algeria, Morocco and Tunisia accounted for nine, nine and six displacements, respectively. All three transcription errors concerned Algeria. Three justified corrections concerned Algeria and one concerned Tunisia.

Three source inconsistencies were repeated in the compilation: the pairs interchanged by Bendjeddou et al. (2016), a mainland pair printed for Agueli Island (Lafri et al. 2018) and a pair falling in the town of Kairouan printed for a farm at El Alem (Selmi et al. 2019). Three further cases are kept in reserve until an independent source confirms them. Four probable displacements were not counted. Two concern Oulad Yakoub, a place reported in two publications but absent from the gazetteer, one concerns a place name shared by several localities, and one concerns ticks pooled from farms with and without a coordinate. Losses of precision, counted separately from the findings, were recorded 23 times, 21 for national points and two for merged points; one record can cover several sites. Five losses concerned Algeria, six Morocco and 12 Tunisia. At 17 localities the radius was too small for the collection described in the source (two in Algeria, 11 in Morocco and four in Tunisia). In 16 cases the comparison used a reference coordinate. At Sidi Makhlouf the circle could not cover the municipality studied.

Three groups of rows were not supported by the cited source. Široký et al. (2009) found no ticks on the seven tortoises examined in the Ourika Valley, and their list of collected ticks gives none for Ademine, yet the compilation lists *Hyalomma aegyptium* (Linnaeus, 1758) at both sites. The 12 rows entered under Yousfi-Monod (1985) describe 12 taxa from cattle at an open market in Oran, whereas the article deals with a single species on dogs. Their counts match those of a study of cattle ticks by Yousfi-Monod and Aeschlimann (1986, Table II), which was probably the intended source. The review also found errors that did not affect coordinates, such as transposed collection dates, a hard tick listed under a soft-tick genus and authors’ given names entered as family names.

### Climate and elevation at the sites compared

Seven collection stations from five publications met the criteria for comparison (Table 2). Six were in Morocco, one in Algeria and none in Tunisia. Two of these publications may share field material, leaving four independent campaigns if they are counted together. Four of the seven stations involved displacements and one involved a national point. At Zouala, Timnoutine, Ait El Qaq and El Ksiba, the published coordinate lay outside the circle. Both the compilation point and the median within the circle differed from the published coordinate on all four main criteria. The difference in precipitation went in both directions. At Zouala the compilation point received 696 mm per year on the climate grid, compared with 108 mm at the published coordinate. At El Ksiba the values were 328 and 694 mm (Fig. 2).

**Fig. 2.**
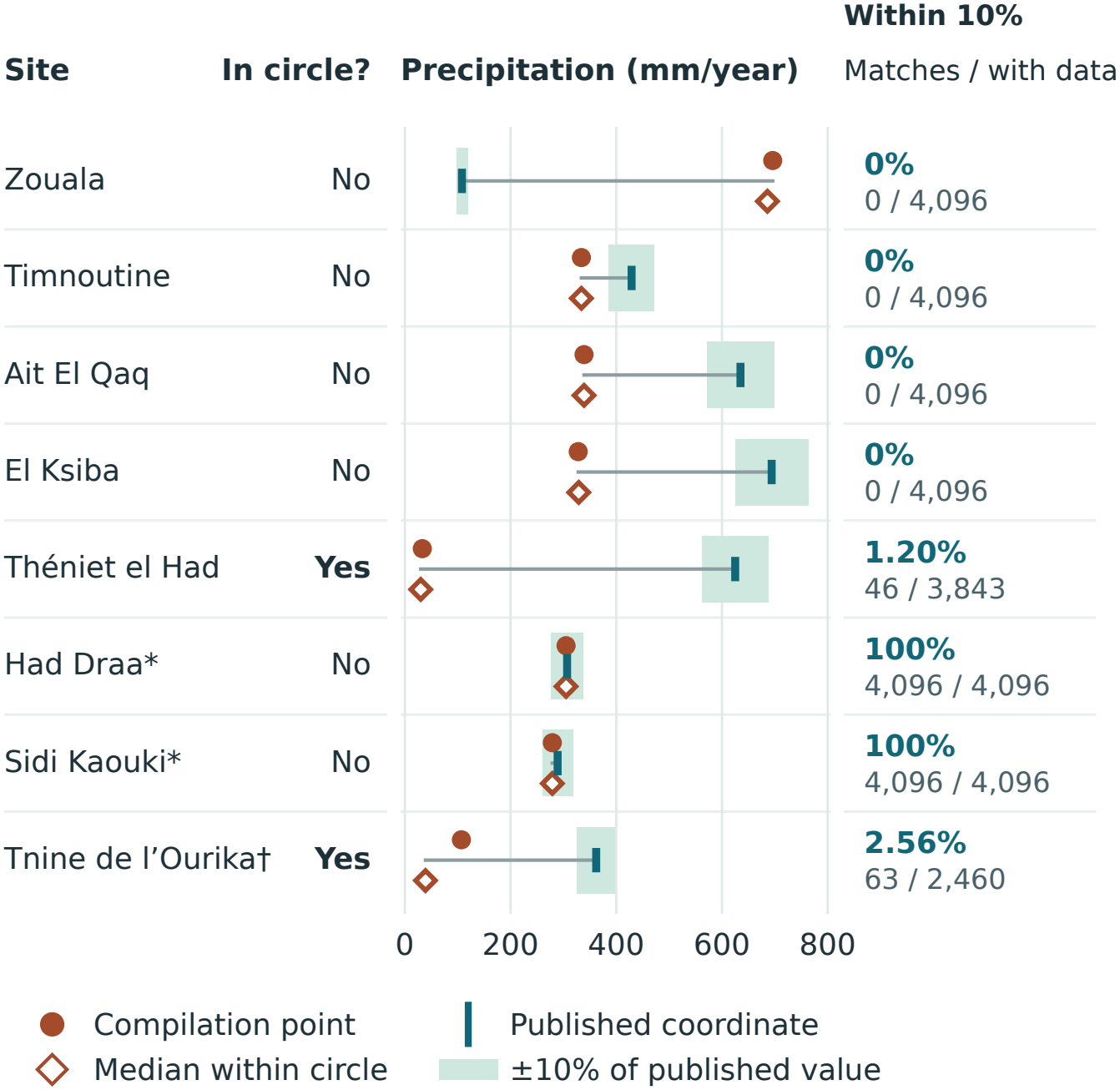
Annual precipitation (WorldClim 1.4, 2.5 arc-minutes) at the eight sites of Table 2. Filled circles show the value at the compilation point, open diamonds the median within the circle and vertical lines the value at the published coordinate. Shading extends 10% on either side of the value at the published coordinate. The right-hand column gives the share of sampled positions with data whose annual precipitation falls strictly inside this band; this exploratory comparison was specified after inspection of the main results. Asterisks mark published coordinates verified at municipal resolution, and the dagger marks a site where the source found no ticks.

**Table 2.** Main comparisons at seven collection stations and one surveyed site, each with the grid cell of the published coordinate as reference. A, compilation point; B, published coordinate as interpreted in Table S1; Tmax, maximum temperature of the warmest month; Tmin, minimum temperature of the coldest month; P, annual precipitation; Elev, elevation class. Radius too small: the published coordinate lies outside the circle, with no evidence of a displacement. A criterion is crossed when Tmax or Tmin differs by at least 1 °C, P by at least 10% of its value at the published coordinate, or the elevation class changes (lower boundaries 200, 600 and 1,200 m). The elevation check compares the 30-arc-second WorldClim 2.1 grid with the elevation given in the field report (tolerance 100 m). Asterisks mark published coordinates verified at municipal resolution. The dagger marks a site where the source found no ticks.

| **Site** | **Source** | **Case** | **A–B (km)** | **Radius (km)** | **B in circle** | **Criteria at point A** | **Criteria for median within circle** | **Elevation check A / B (m)** |
|---|---|---|---|---|---|---|---|---|
| Zouala | Palomar et al. 2013 | Displacement | 397 | 5.4 | no | Tmax, Tmin, P, Elev | Tmax, Tmin, P, Elev | no field elevation |
| Timnoutine | Laghzaoui et al. 2022 | Displacement | 252 | 2.4 | no | Tmax, Tmin, P, Elev | Tmax, Tmin, P, Elev | 674 / 95 |
| Ait El Qaq | Er-Rguibi et al. 2021 | Displacement | 162 | 1.7 | no | Tmax, Tmin, P, Elev | Tmax, Tmin, P, Elev | 1,498 / 34 |
| El Ksiba | Harris et al. 2013 | Displacement | 279 | 1.9 | no | Tmax, Tmin, P, Elev | Tmax, Tmin, P, Elev | no field elevation |
| Théniet el Had | Norte et al. 2022 | National point | 882 | 1,151 | yes | Tmax, Tmin, P, Elev | Tmax, Tmin, P, Elev | no field elevation |
| Had Draa* | Laghzaoui et al. 2022 | Radius too small | 6.7 | 0.7 | no | Elev | Elev | 102 / 101 |
| Sidi Kaouki* | Laghzaoui et al. 2022 | Radius too small | 9.7 | 1.5 | no | none | none | 97 / 13 |
| Tnine de l’Ourika† | Široký et al. 2009 | National point | 386 | 1,116 | yes | Tmax, Tmin, P | Tmax, Tmin, P, Elev | 300 / 6 |

For Théniet el Had, the comparison used a record pooling 70 ticks from seven sites in northern Algeria (Norte et al. 2022). The compilation assigns that record to the national point with a radius of 1,151 km. A second row, from Harris et al. (2013), keeps the printed coordinate of the station. The national circle contained this coordinate, yet annual precipitation was 625 mm at the published coordinate, 33 mm at the compilation point and 30 mm for the median within the circle. This comparison concerns the reuse of national points from the compilation; Matulis et al. (2025) did not plot national points on their own distribution map.

At Had Draa, both the compilation point and the median within the circle gave an elevation of 229 m, compared with 172 m at the published coordinate. Elevation was the only main criterion that changed, and shifting the class boundaries in either direction removed the change of class. At Sidi Kaouki, neither the compilation point nor the median within the circle crossed a main threshold. The minimum temperature of the coldest month differed by 0.9 °C, and annual precipitation was 279 mm at the compilation point and 289 mm at the published coordinate. The sensitivity analyses gave the opposite result at this station. Lowering the class boundaries by 100 m separated both positions from the published coordinate (9 and 115 m), and the interquartile-range criterion flagged the 0.9 °C difference. Without Tnine de l’Ourika, however, the threshold rises from 0.8 to 1.2 °C.

At Tnine de l’Ourika, where the source found no ticks, the compilation record also lies at a national point. Annual precipitation was 362 mm at the published coordinate, 107 mm at the compilation point and 39 mm for the median within the circle.

Three field reports gave the elevation of five sites, which allowed a check against the finer elevation grid. At Timnoutine, Ait El Qaq and Tnine de l’Ourika, the grid at the published coordinate came within 100 m of the reported elevation, whereas the compilation point differed by 674, 1,498 and 300 m. At Had Draa the check could not distinguish between the two positions, which differed from the reported elevation by 102 and 101 m. At Sidi Kaouki both positions fell within the tolerance.

Across the seven collection stations, the difference in precipitation seasonality (BIO15, compilation point minus published coordinate) ranged from −20 to +35 percentage points. Filling missing cells from their neighbours and using a 5-arc-minute elevation grid left the main classifications unchanged at all seven stations. At the negative site in the Ourika Valley, the coarser grid also indicated a change in elevation class at the compilation point. Excluding that site from the interquartile ranges changed two secondary comparisons. In addition to Sidi Kaouki, the 2.1 °C difference in maximum temperature at Timnoutine exceeded the eight-site threshold (1.93 °C) but fell below the seven-site threshold (2.24 °C). The primary 1 °C criterion was unchanged. Neither precipitation variable changed classification.

Only at Timnoutine did the rounding margin overlap two grid cells. The published longitude (7°15′ W) falls on their common boundary. Annual precipitation was 429 mm in the reference cell and 409 mm in the cell immediately west, compared with 334 mm at the compilation point. The absolute difference fell from 95 to 75 mm with the western cell. The point and the median still differed from the reference on all four criteria (rounding_cells.tsv).

### Share of each circle with precipitation similar to the published coordinate (exploratory)

At Théniet el Had, 253 of 4,096 draws fell in grid cells without precipitation data. Of the 3,843 draws with data, 46 (1.20%) had annual precipitation within the 10% band around the 625 mm at the published coordinate (Fig. 2). At Had Draa and Sidi Kaouki, the published coordinate lay outside the circle, yet all 4,096 sampled positions in each circle had similar precipitation. The sampled positions occupied only four and two grid cells, respectively. At each of the four displaced stations, none of the 4,096 draws met the precipitation criterion. At Tnine de l’Ourika, 63 of 2,460 positions did (2.56%).

## Discussion

Returning to the field reports changed both the number and the precision of the tick localities available for Algeria, Morocco and Tunisia. The reports documented 135 collection localities, 15 of them without a row in the compilation, and the comparison gave 31 findings and 23 losses of precision. Tunisia had the largest number of localities but contributed 22 of the 25 administrative areas. Restricting the comparison to stations gives 19 in Tunisia, 38 in Algeria and 34 in Morocco. These differences reflect how the studies reported their collections and cannot be used to rank sampling effort. At the four displaced stations compared for climate, annual precipitation differed by 95 to 588 mm between the compilation point and the published coordinate, and the elevation class changed at all four.

### What the field reports allow to be located

A locality can be documented well enough for a regional inventory and still be too imprecise to be assigned the climate of a single grid cell. A station ties the collection to one site, whereas an administrative area may attribute the ticks to a municipality without specifying where within it they were collected. Other compilations grade this difference. Sinka et al. (2010), for example, classified *Anopheles* sites from points to large polygons according to the area they represent and used only the smaller classes in their models. In the present register, the unit chosen moves the total from 91 stations to 135 localities when both kinds of area are included. The 51 names set aside may overlap localities already counted. Less precise records are still worth keeping. Using only precisely georeferenced records risks undersampling the environmental and geographical range of a species, and in the tests of Smith et al. (2023), adding imprecise records assigned by an explicit rule improved niche models and estimates of niche breadth.

A study site is not always a collection locality. No ticks were found at Imlil (Er-Rguibi et al. 2021) or in the Ourika Valley (Široký et al. 2009), although the compilation lists a record for the latter. Noll et al. (2023) met a related difficulty in the recent Western Palearctic literature. Of 695 publications read in full, they removed 152 because of uncertain coordinates, including the centres of large administrative divisions, cities or national parks, and sampling sites that could not be linked to the species found at each of them. Hosts add another source of doubt. Nymphs of *Hyalomma rufipes* Koch, 1844 found on northward-migrating birds in Norway must have been carried from the Mediterranean region (Hasle 2013), and Zhou et al. (2025) kept the capture sites of migratory birds apart from the presence records in their model of this species. At Zouala, where the ticks came from migratory birds (Palomar et al. 2013), the register documents where the birds were caught. Reading the results site by site, together with the sampling methods, shows what each record can support.

The printed coordinate should not be taken at face value either. The compilers were right to change it at Sidi Fredj (Sidi Ferruch), Bouhadjar and El Alia, where the source names one place and prints the coordinate of another (Table S2). Agueli Island shows why each row has to be read separately. Two articles by the same team print the same mainland pair for the island (Lafri et al. 2017, 2018); the compilation moved one record to the island and left the other on the mainland, 6.9 km away. At Bouhadjar, the printed pair lies 29 km from the municipality shown on the map of the source (Benyahia et al. 2022). In other cases the compilation point introduced a new discrepancy. One row for El Ghora, near El Tarf, was attached to a place of similar name 637 km from the printed coordinate. Half of the displacements came from such matches between a place name and a gazetteer entry. In 13 displacements, the printed coordinate, still present in the original field, would have revealed the problem. Keeping the original coordinate next to the interpreted one, as the georeferencing guidelines recommend (Chapman and Wieczorek 2020), is what made these checks possible.

National points arise when an unclear locality is georeferenced at the country level, with a radius reaching the farthest edge of the country (Lilak et al. 2024). Such a circle is drawn to contain the whole country, so it says nothing about how well the national point represents a given station. The radius itself can also be wrong. Nymphs collected in a burrow in the plain of Béni Ounif, near the Moroccan border (Foley and Parrot 1929), were placed at the national point for Algeria with a radius of only 11.4 km, and the circle misses the whole region. A case like this one has to be checked by hand, and Zizka et al. (2019) noted that manual cleaning is slow and can introduce subjectivity when decisions are poorly documented. For this reason Table S2 gives, for each decision, the passage of the source and the independent reference used.

### Interpreting the climate comparisons

Théniet el Had illustrates the effect of assigning a single climate to a pooled record. The climate grid gives 625 mm of annual precipitation at the published coordinate in the Tell Atlas and 33 mm at the national point in the Sahara. For United States counties, Park and Davis (2017) found that the mean or median climate of a county approximated the climate of specimen records better than the climate at the county centroid. At Théniet el Had, the median over a circle extending across national borders was 30 mm. The local coordinate available in the separate record of Harris et al. (2013) would allow a user to extract the value for that station directly.

At Had Draa and Sidi Kaouki, annual precipitation was similar to that at the published coordinate throughout the small circles (radii of 0.7 and 1.5 km). This agreement concerns one variable at the resolution of the climate grid. At Had Draa the elevation class still changed, and at Sidi Kaouki the minimum temperature differed by 0.9 °C. Repeated draws in a few cells describe the area represented by those cells and add no independent climate observations. Many studies of positional uncertainty have added simulated error to accurate records (Bloom et al. 2018; Smith et al. 2023). Graham et al. (2008), for example, displaced coordinates with a standard deviation of 5 km; model performance fell in three of their four regions, although predictions remained fairly accurate for most species. The errors documented here are of another kind. They arise at identifiable steps of the compilation and reach several hundred kilometres. Summarising values over a circle also has limitations. Positions sampled uniformly by area show how much of the mapped circle has a given value, but not where within it the collectors worked. Where a circle extends over the sea, many sampled positions have no grid value, so the number of positions with data should accompany any such comparison.

### Limitations of the comparisons

Most of the sites compared were examined because the review suspected a problem there. They illustrate what can happen to a record, but they cannot indicate how often geographical errors or changes in assigned climate occur across the compilation. The localities also depend on the sources cited in the compilation, on the texts that could be obtained and on the counting rule, which was clarified after a first count. A rule that admitted place names without a stated extent would give a higher total. Forty-two positions could not be confirmed or were contradictory, partly because small places are missing from the gazetteer. The positions rated as consistent were checked at the scale of the feature found, and a farm in the right municipality may still lie several kilometres from its reference position. The number of compilation rows is a poor guide to the area actually sampled, because of broad administrative records and unsampled parts of study areas. Species identifications were not re-examined. Checks of selected evidence cannot estimate the residual frequency of extraction errors. Of the 65 publications credited, a document was held for 53 and consultation of the text was recorded for five others. For six, the extent of the material consulted could not be reconstructed. One relied on partial evidence. These categories describe the available documentation and do not establish that every article was read in full.

At Had Draa and Sidi Kaouki, where the gazetteer confirmed only the municipality, the outcome of the comparison depends on local relief, on the grid resolution and on how the authors obtained the printed coordinate. Reported field elevations helped evaluate some coordinates, but not when both positions had similar elevations or differed from the reported elevation by nearly the same amount, as at Had Draa.

The climate grid has its own uncertainty. It was interpolated from weather stations that are sparse in the Sahara, and its uncertainty is highest in mountains and in poorly sampled areas (Hijmans et al. 2005). Another climate dataset, such as that of Karger et al. (2017), could give other values at the same points. Climate normals describe average conditions at the resolution of the grid, whereas ticks respond to the microclimate of the litter and vegetation where they shelter (Estrada-Peña et al. 2013). Precipitation and elevation serve here to compare positions and are not proposed as predictors of tick distribution.

### Implications for documenting locality information

A useful record gives what the source says about the collection, the coordinate as published and the interpretation made during compilation. The Darwin Core standard already has separate terms for the original coordinates, the uncertainty radius, and the protocol, sources and remarks of the georeferencing (Darwin Core Maintenance Group 2021). A record should also specify whether the ticks can be assigned to a station, to an area or only to a broader region. Records can then be used at the scale they support, and each decision can be checked. The radius is most informative when its basis is recorded with it, because uncertainty values tend to cluster at a few values that can be traced to particular regions of the world (Marcer et al. 2022). Field reports can help by giving tick counts by collection site, by naming the place in a form that a gazetteer can find and by stating whether a printed coordinate marks the sampled site or only a reference point for the study area. Rubel et al. (2014) argued that exact coordinates for all described tick locations should be standard in modern papers. Hekimoglu et al. (2023) made the same recommendation after modelling the distribution of *H. marginatum*, and Zhou et al. (2025) asked for coordinates as precise as possible instead of the names of districts.

For users who assign climate values, the radius is a starting point for seeing which places a record could represent. Moudrý et al. (2024) suggested using grid cells at least twice as large as the positional uncertainty. A radius of hundreds of kilometres cannot meet this condition at the resolutions used here, and in fine-scale simulations a coarser grid did not compensate for positional error (Gábor et al. 2022). An imprecise record can instead be stored as a polygon classified by size, as in a global compendium of occurrences of two *Aedes* vectors (Kraemer et al. 2015). Records placed at the centre of administrative units bias the estimated relationships between a species and its environment, and this bias can be corrected when the polygon containing the true location is known (Hefley et al. 2017). A verified area is therefore more useful than its central point. When a verified position is available, comparing it with the value at the compilation point and the median within the circle shows whether these summaries describe a different environment. Maps of tick-borne disease risk illustrate one use of such records. Messina et al. (2015) mapped Crimean-Congo haemorrhagic fever from point and polygon records and removed polygons larger than one square degree. Models of *H. marginatum* that include North Africa have used locations compiled from the literature (Hekimoglu et al. 2023) or records from GBIF, filtered for duplicates and for the distance between records (Celina et al. 2023). Climatic similarity alone cannot establish abundance or disease risk (Estrada-Peña et al. 2013). The register lets users check the evidence for each position before fitting a model.

## Conclusions

The field reports cited in one regional compilation document 135 collection localities of ticks in Algeria, Morocco and Tunisia. Fifteen had no corresponding row in the compilation. Distinguishing the 91 individual stations from the 44 areas preserves information that would be lost if all records were treated as points. At four selected stations, documented displacements changed the precipitation, temperature and elevation assigned to the records. The selected stations cannot establish how often such discrepancies occur across the compilation. Keeping the original locality description, the published coordinate and the evidence for each geographical decision allows users to select records at the spatial scale their analysis requires.

## Supporting information

Table S1 (Online Resource 1)

Table S2 (Online Resource 2)

## Statements and Declarations

### Author contributions

Raouf Amara Korba: conceptualization, methodology, investigation, data curation, formal analysis, visualization, writing – original draft, writing – review and editing. Belkacem Aimene Boulaouad, Saïd Chaouki Boubidi and Tahar Kernif: validation, writing – review and editing.

### Data availability

Tables S1 and S2 accompany this article. The register, reference entries, geographical findings, analysis code and climate comparisons are included in the accompanying Zenodo dataset (https://doi.org/10.5281/zenodo.25410699).

## Supplementary information

**Online Resource 1 (Table S1)** Collection localities of ticks in Algeria, Morocco and Tunisia (135 localities). For each locality: position, its basis, result and scale of the check, coordinate as printed and its precision, rounding margin, field reports with DOI or full reference, compilation rows concerned, compilation point and radius, distance between the two positions and finding. The country and Sequence number identify each row in the compilation. Further sheets link the localities to 303 compilation rows (323 links), and list the 51 place names set aside, the 18 other places not counted and the 65 field reports (xlsx)

**Online Resource 2 (Table S2)** Geographical findings: 31 findings, three source inconsistencies, three cases kept in reserve, four probable displacements not counted, three groups of rows not supported by the cited source and 23 losses of precision. For each case: sources, compilation rows, compilation point and radius, published or reference position and its basis, distance, evidence and its location in the source (xlsx)

